# Assessing Groundwater microbiomes from the northeast karst aquifer in the Yucatan Peninsula, Mexico

**DOI:** 10.64898/2026.12.23.776547

**Authors:** Cecilia Hernández-Zepeda, Víctor Hugo Carrillo-Jovel, Gabriela Rosiles-González, Miriam Carrillo-Díaz de León, Seth A. Steichen, Oscar Alberto Moreno-Valenzuela, Judith K. Brown, José Q. García Maldonado

## Abstract

Groundwater microbiomes from karst aquifers are often less studied than those from other aquatic environments, despite the well-known importance of understanding the biological complexity of groundwater resources, especially in vulnerable karst aquifers. The primary objective of this study was to analyze the composition and structure of microbial communities in groundwater from the northeast karst aquifer in Quintana Roo, Mexico. During the rainy season, five water samples were collected from a wetland (YB04), three sinkholes (YB05, YB08, YB13), and one doline lake (YB09). Total DNA was isolated, and the 16S rRNA gene was sequenced through an Illumina platform. A total of 350 530 high-quality reads were obtained, and 1 669 Amplicon Sequence Variants (ASVs) were identified. All samples exhibited Actinobacteriota and Proteobacteria as the dominant phyla (16-25%), except for the doline lake, where Cyanobacteria was the most abundant (29%). Alpha diversity measured by the Shannon index ranged from 3.7 at the doline lake (YB09) to 5.4 at the sinkhole site (YB05). Bray-Curtis dissimilarity analysis revealed that the doline lake (YB09) harbored the bacterial community with the most divergent structure, whereas the two sinkhole sites (YB05 and YB08) showed the greatest structural similarity. This study expands knowledge of the diversity and structure of groundwater bacterial communities in a karst aquifer in Mexico, providing baseline data for future monitoring and conservation of these vulnerable ecosystems.

## 1. Introduction

Microorganisms are the most abundant component of the biosphere and are fundamental to maintaining all life systems. They can inhabit virtually any place on Earth, including extreme environments such as groundwater, where light is absent, nutrient availability and temperatures are low [1]. Unique microbial communities are adapted to survive in extreme environments, such as those associated with intricately interconnected groundwater systems of karst aquifers. These aquifers are characterized by dissolution conduits, caves, and sinkholes and often serve as a primary source of freshwater for human consumption, while also supporting a diverse array of microorganisms and other life forms. Monitoring the diversity and dynamic composition of microbial communities in karst aquatic ecosystems can provide insights into interactions between environmental factors and groundwater, revealing important information about water availability and quality, as well as spatial and temporal changes [2].

Unfortunately, the unique features of karst aquifers make them vulnerable to pollution [3], including high porosity that facilitates the percolation of rainwater carrying contaminants to the water table, and rapid flow rates that can easily transport contaminants over large distances [4]. Therefore, understanding the dynamics of the microbiome associated with karst aquifers provides important insights into how human activities affect groundwater quality in karst aquifers [5]. Routine monitoring of microbial diversity and abundance in karst aquifers offers a means of evaluating their ecological health in relation to human activities and drinking water sustainability. Although there is considerable spatial and temporal information about the microbiomes associated with marine and surface freshwater environments [6, 7, 8, 9], there are very few analogous studies of the microbiome associated with karst aquifers, despite their importance as invaluable sources of freshwater [10].

Recently, a year-long study of a karst spring reported the presence of a ‘stable’ bacterial core community, leading to the identification of a candidate phylum that could serve as an indicator for monitoring environmental pollution in the surrounding karst [11]. However, other studies have shown that distinct microbial communities can occur depending on the sampling site within a karst groundwater environment [12, 13]. Moreover, in karst groundwater, abundant taxa are associated with maintaining bacterial community stability, whereas rare taxa are more responsive to changes in specific environmental factors [14]. These observations indicate that understanding this complex aquatic ecosystem will require detailed studies of the distributions and ecological contributions of the microbiota associated with each individual environment within the karst aquifer.

The Yucatan Peninsula (YP) karst aquifer of Mexico is among the most extensive worldwide [15]. The YP is a karst terrain formed mainly of limestone, shaped by long-term dissolution by rainwater. This has resulted in a distinctive karstic landscape and the preponderance of structures known as sinkholes or “cenotes” [16] through which groundwater can eventually reach the surface. Sinkholes constitute peculiar aquatic ecosystems for the study of their associated microbiomes, since they are subjected to an increase in touristic activities [17] and an increase in contamination from anthropogenic activities over the last decades [15, 18, 19, 20, 21].

While estimates exceed 4,000 sinkholes, this figure is based on only one of the three states in Mexico that comprise the Yucatán Peninsula (YP) [22], and the exact number of sinkholes across the entire peninsula remains unknown. Thus far in the YP, studies involving water samples collected from sinkholes have focused on characterization of microbial diversity and spatial distribution, and on the microbiome in relation to pollution from anthropogenic activities [23, 24, 25, 26, 27]. An analysis of groundwater collected from sinkholes in the YP reported a taxonomically stable bacterial community, apparently sustained by warm, homogeneous groundwater temperatures and high nutrient inputs associated with human activities [23]. A study of sediment samples collected from sinkholes in the same aquifer found differences between microbial communities in coastal and inland sinkholes, indicating that dominant microbial taxa varied by sinkhole type [26]. Also, metagenomic analysis of sediment samples from two sinkholes located in the coastal wetlands of the YP aquifer, one that was contaminated and the other pristine, showed decreased bacterial diversity at the contaminated site compared to the undisturbed site [25]. This was considered directly attributable to anthropogenic effects on microbiome composition. Finally, an extensive study of groundwater from sinkholes and caves on the Caribbean side of the YP has revealed that variability in extant microbial community diversity and abundance is evident across geographic distance, water-column depth, and cenote or cave type [27]. However, the underlying factors driving this extensive variability are not well understood.

Although several studies provide relevant information on microbial communities in sinkholes in this karst aquifer, most have focused on the coastal areas of the aquifer’s northern and eastern regions, and there is still a need for further exploration to fully understand the spatial and temporal distribution of the microbiome and how anthropogenic activities and changes in water quality can impact the composition of the core taxa. Moreover, it is essential to understand the extent to which the particular characteristics of different aquatic ecosystems can affect the composition and structure of microbial communities. In this study, the bacterial community composition and structure associated with different YP karst aquifer environments were characterized through 16S rRNA Illumina sequencing in water samples collected from one wetland, one doline lake, and three sinkholes in the northeast aquifer in the state of Quintana Roo, Mexico.

## 2. Materials and methods

### 2.1. Study sites

Water samples were collected in the northeast karst aquifer in Quintana Roo, Mexico (Fig 1), from three distinct aquifer environments, as follows: Sample YB04 was collected from a wetland, and sample YB09 was collected from a doline lake. The samples YB05, YB08, and YB13 were each collected from a different sinkhole. The sinkholes associated with samples YB05 and YB13, respectively, are located near a secluded Natural Protected Area (Área de Protección de Flora y Fauna Yum Balam). In contrast, the other three water samples were collected from rural recreational sites.

**Fig 1.**
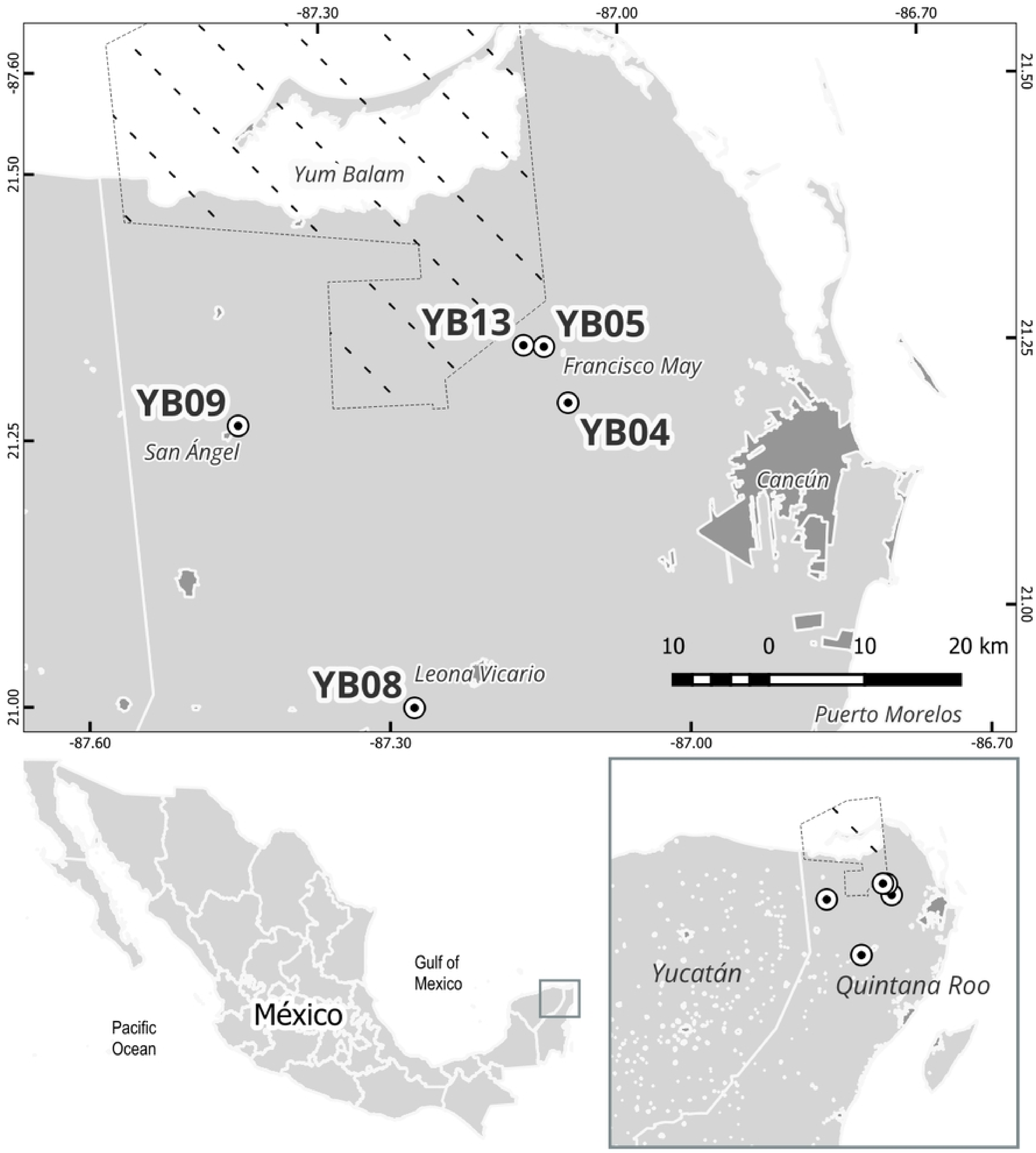
Map showing the sites where water samples were collected in the northeast aquifer of Quintana Roo, Mexico.

### 2.2. Sample collection

Samples with volumes of 1-20 L were collected into sterile bottles by immersing the bottles in water below the surface. The samples were held on ice and transported to the laboratory for same-day processing. Samples were filtered through a 0.45 μm nitrocellulose membrane and stored at -20 °C for further DNA extraction. Environmental parameters, including Temperature, Electrical Conductivity (EC), Total Dissolved Solids (TDS), and Dissolved Oxygen (DO), were quantified *in situ* using a YSI 650 QS (Yellow Springs, OH, USA), and pH was measured with a multiparameter Hach HQD (Loveland, CO, USA).

### 2.3. Total DNA isolation

Total DNA was isolated from membranes using the Qiagen DNeasy Plant Mini Kit (Qiagen, Valencia, CA, USA). Frozen membranes were placed in sterile Eppendorf tubes containing 400 μl of AP1 solution and 4 μl of RNase A. The membranes were disrupted with a pestle, vortexed for 10 s, and incubated at 65° C for 10 minutes. The contents of the tube were extracted following the manufacturer’s instructions. Total DNA was eluted in 50 μl of deionized water, quantified with a NanoDrop 1000 (Thermo Fisher Scientific, Wilmington, DE), and stored at -20° C for further analysis.

### 2.4. PCR amplification and sequencing of the V4 hypervariable region of the 16S rRNA gene

Isolated DNA samples from each site were sent to the Laubitz Laboratory at the University of Arizona for PCR amplification targeting the V4 hypervariable region of the 16S rRNA gene using primers 515F (5′-GTG CCA GCM GCC GCG GTA A-3′) and 806R (5′-GGA CTA CVS GGG TAT CTA AT-3′) [28], harboring an Illumina-compatible barcode per sample as described by previously published methods [29]. Briefly, amplicons were quantified using Picogreen (Invitrogen, Carlsbad, CA, USA), and approximately 240 ng per sample were pooled, and library materials were run on an electrophoresis gel to remove primer dimers. The expected size band (400 bp) was excised from the gel using the UltraClean DNA Purification and UltraClean PCR Clean-up kits (QIAGEN, Hilden, Germany) following the manufacturer’s instructions. The pooled library was analyzed using quantitative PCR amplification using the KAPA Library Quantification Kit (KAPA Biosystems, Wilmington, MA, USA), and 5% of the control PhiX library and sequencing was carried out on an Illumina MiSeq (Illumina, San Diego, CA, USA).

### 2.5. Bioinformatic analysis

The paired-end reads obtained from Illumina MiSeq were analyzed using QIIME2 (version 2019.10 workflow [30]. Forward and reverse reads were trimmed to positions 30 at the 5′ end and 240 at the 3′ end, and low-quality reads were removed using the DADA2 plugin [31]. Chimeras were subsequently removed using the consensus method. The resulting representative sequences were clustered into Amplicon Sequence Variants (ASVs) and taxonomically classified against the SILVA 138.1 database [32].

The R environment was used for graphical visualization and statistical analysis, using the phyloseq [33] and ggplot2 [34] libraries. Mitochondria, chloroplasts, and unassigned sequences were removed, and the remaining reads were standardized to the lowest sequencing depth. Alpha diversity metrics, including richness (observed ASVs) and the Shannon and Simpson indices, were calculated. A Bray–Curtis dissimilarity matrix was computed to assess beta diversity. In addition, the MicrobiotaProcess package [35] was used to make relative abundance graphs.

The sequences obtained from five environmental water samples collected in the northeast karst aquifer of Quintana Roo were submitted to the NCBI online repository. The data are available under the BioProject PRJNA1405140 in GenBank.

## 3. Results

### 3.1. Physicochemical variables

Physicochemical parameters were determined for the water samples collected at each study site (Table 1). The pH ranged from neutral to slightly basic, with most values spanning 7.4 and 7.9. The temperature of the water samples ranged from 25 to 28.8° C, Electrical Conductivity (EC) from 356 to 712 μS cm^-1^, and Total Dissolved Solids (TDS) from 220 to 463 mg L^-1,^ while the Dissolved Oxygen (DO) ranged from 5 to 13.8 mg L^-1^.

**Table 1.** Physicochemical variables from water samples collected at the five study sites.

| **Sample ID** | **Site Name** | **Water type** | **pH** | **T °C** | **EC (µS cm<sup>-1</sup>)** | **TDS (mg L<sup>-1</sup>)** | **DO (mg L<sup>-1</sup>)** |
|---|---|---|---|---|---|---|---|
| **YB04** | Aguada | Wetland | 7.7 | 27.5 | 356 | 220 | 13.8 |
| **YB05** | San Pablo | Sinkhole | 7.4 | 26.4 | 500 | 316 | 5.0 |
| **YB08** | Leona Vicario | Sinkhole | 7.9 | 28.8 | 677 | 410 | 7.49 |
| **YB09** | Laguna San José | Doline lake | 7.8 | 28.6 | 405 | 246 | 7.23 |
| **YB13** | Nenufar | Sinkhole | 7.8* | 25 | 712 | 463 | 0.77 |

**\***The value was manually corrected due to human error during the collection of the data.

### 3.2 Microbial community composition and diversity

A total of 350 530 high-quality reads were obtained from 405 278 raw reads from the five water samples. High-quality reads ranged from 54 958 to 73 178, with an average of 65 717 reads per sample. The highest number of reads was observed in site YB08 from a sinkhole, and the lowest number at site YB09 from the doline lake (Table 2). Among all of the water samples, 1 669 ASVs were identified after filtering. The number of ASVs ranged from the lowest of 337 for the YB09 doline lake sample to the highest of 660 for the YB05 sinkhole sample (Table 2). Taxonomic classification of the ASVs yielded bacterial assignments to 30 phyla, 79 classes, 196 orders, 290 families, 422 genera, and 594 species.

**Table 2.** Estimation of the diversity of water samples from the northeast aquifer in Quintana Roo, Mexico.

| **Sample name** | **Filtered reads** | **Water type** | **Observed ASVs** | **Shannon index** | **Simpson index** |
|---|---|---|---|---|---|
| **YB04** | 66 988 | Wetland | 648 | 5.0 | 0.97 |
| **YB05** | 61 423 | Sinkhole | 660 | 5.4 | 0.98 |
| **YB08** | 73 178 | Sinkhole | 526 | 4.8 | 0.97 |
| **YB09** | 54 958 | Doline lake | 337 | 3.7 | 0.90 |
| **YB13** | 72 041 | Sinkhole | 558 | 4.9 | 0.98 |

The Shannon index values for the five sites ranged from 3.7 at the doline lake site YB09 to 5.4 at site YB05, one of the three sinkhole samples. Overall, high diversity was observed across all sites, as indicated by the Simpson index, with values ranging from 0.90 at the doline lake site YB09 to 0.98 at two sinkhole sites, YB05 and YB13 (Table 2).

The dissimilarity analysis indicated that the bacterial community in the water sample from site YB09, the doline lake, was the most divergent, making it distinct from the others. In contrast, communities from water samples YB05 and YB08, collected from sinkholes, exhibited similarity (Fig 2).

**Fig 2.**
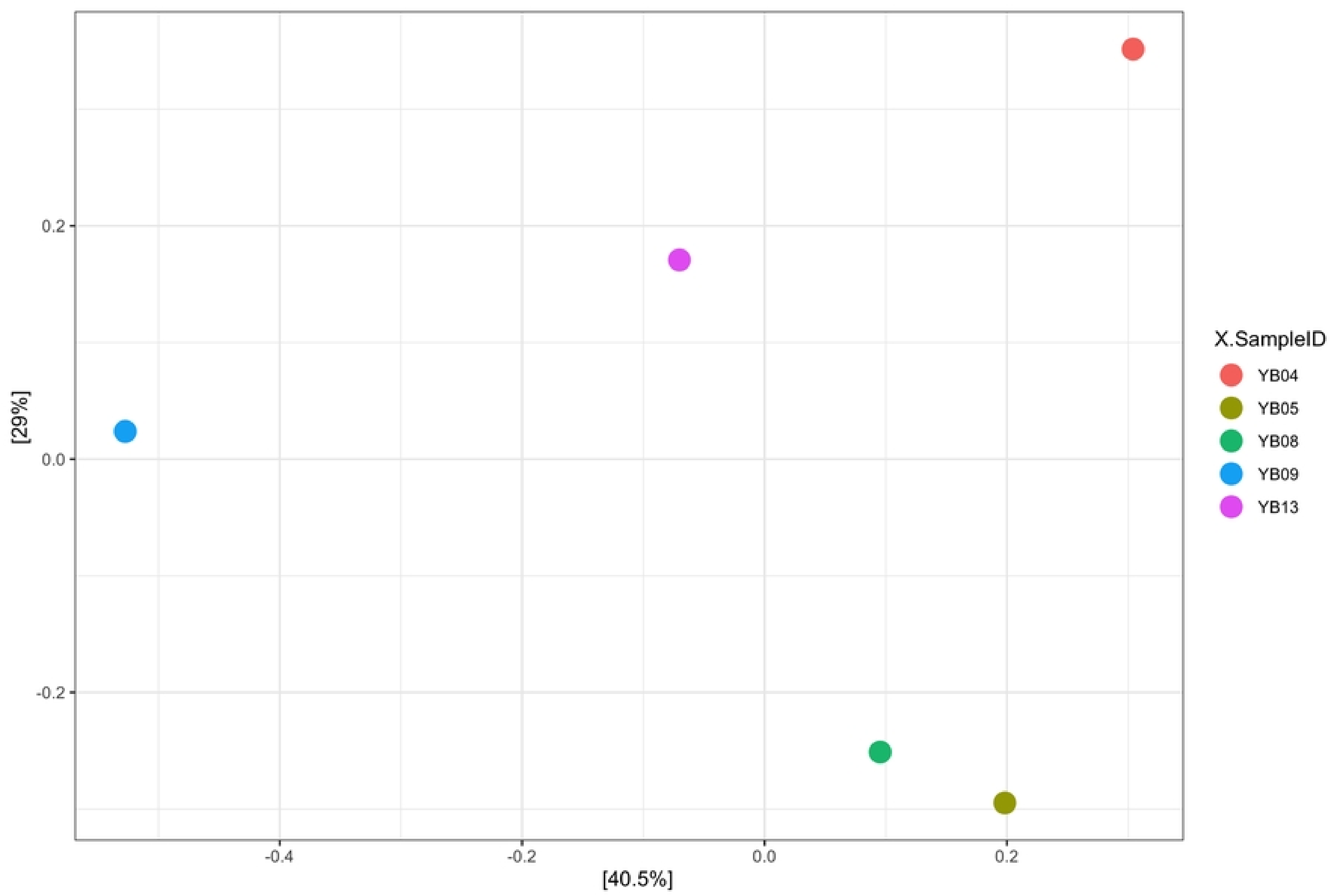
Dissimilarity analysis of bacterial community composition across samples using Bray-Curtis.

The most-represented phyla in all sinkhole samples and the wetland sample (YB04, YB05, YB08 and YB13) were Actinobacteriota at 20-25%, Bacteroidota at 17-23%, and Proteobacteria at 16-22%. In contrast, the most abundant phylum in sample YB09 from the doline lake was Cyanobacteria at 29%, followed by Proteobacteria at 18% and Actinobacteriota at 17% of the total bacterial composition (Fig 3a). The core composition of the bacterial community also included other abundant phyla, such as Verrucomicrobiota (13-15%) in sinkhole samples YB08 and YB13, and Planctomycetota (11-13%) in the wetland YB04 sample and sinkhole samples YB05 and YB08 (Fig 3a).

**Fig 3.**
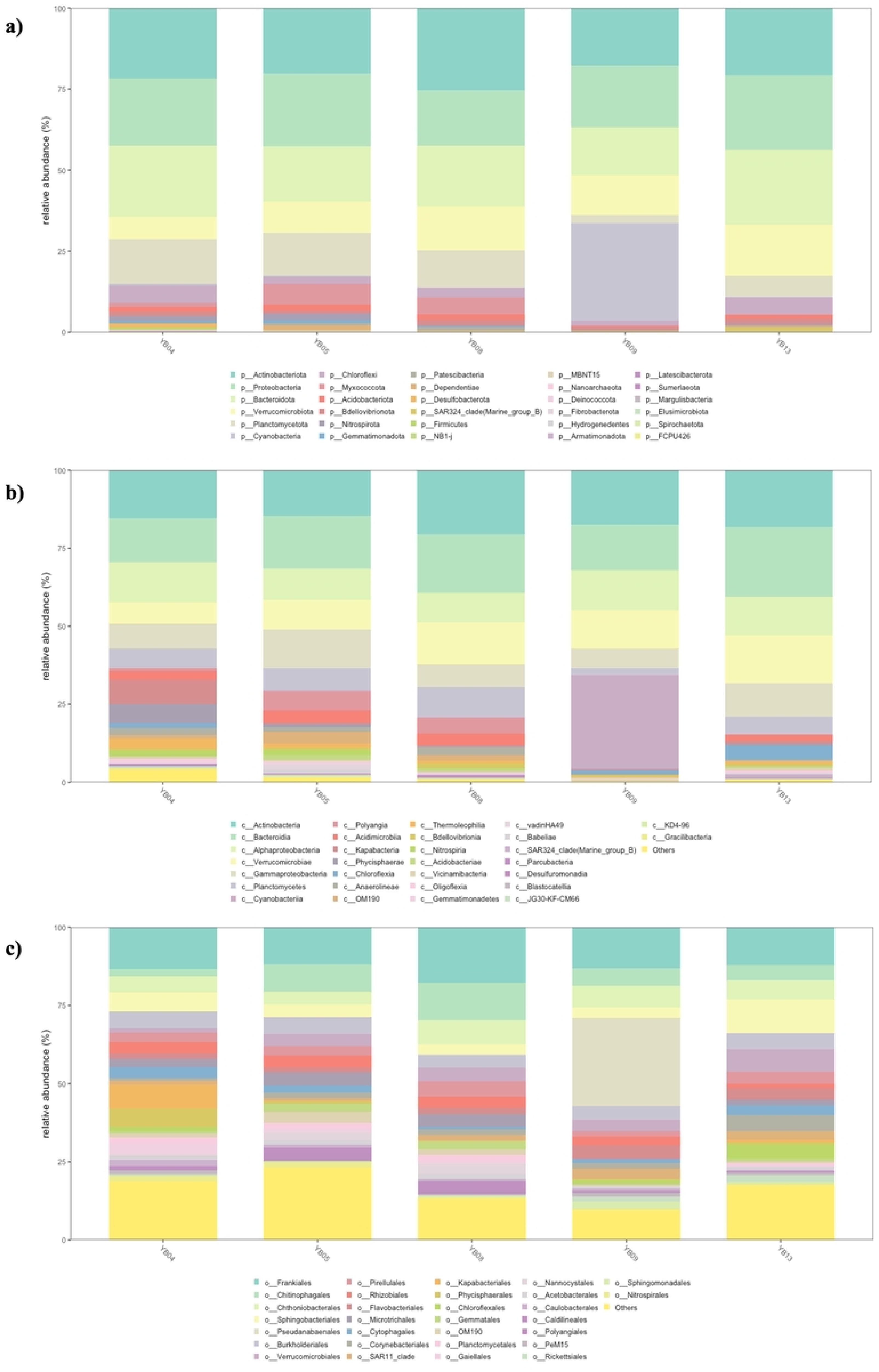
Distribution and relative abundance (%) of the dominant bacterial communities from water samples collected in the northeast aquifer in Quintana Roo at a) phylum, b) class, and c) order level.

At the class level, Actinobacteria (14-20%), Bacteroidia (14-22%), and Alphaproteobacteria (9-12%) were the most abundant taxa across the sinkhole samples YB05, YB08, and YB13, and the wetland sample YB04. In the doline lake sample YB09, Cyanobacteria was the most abundant class (29%), followed by Actinobacteria (17%), Bacteroidia (14%), and Alphaproteobacteria (12%) (Figure 3b). Among the most abundant classes identified across all samples, Verrucomicrobiae (6-15%) and Gammaproteobacteria (6-12%) were also prominent (Fig 3b).

At the order level, the most abundant were Frankiales (12-17%) in the wetland sample YB04 and the sinkholes YB05, YB08, and YB13, whereas Pseudanabaenales (28%) was the most abundant, associated with sample YB09 from the doline lake (Fig 3c). Other abundant orders identified across all samples were Chitinophagales (2-12%), Chthoniobacterales (3-7%), and Sphingobacteriales (3-10%) (Figure 3c).

The most represented genus in the wetland (YB04) and sinkhole samples (YB05, YB08 and YB13) belonged exclusively to the hgcl clade (11-17%). In contrast, *Pseudanabaena* PCC-7429, at 28%, was the most represented bacterial genus in sample YB09 from the doline lake (Fig 4).

**Fig 4.**
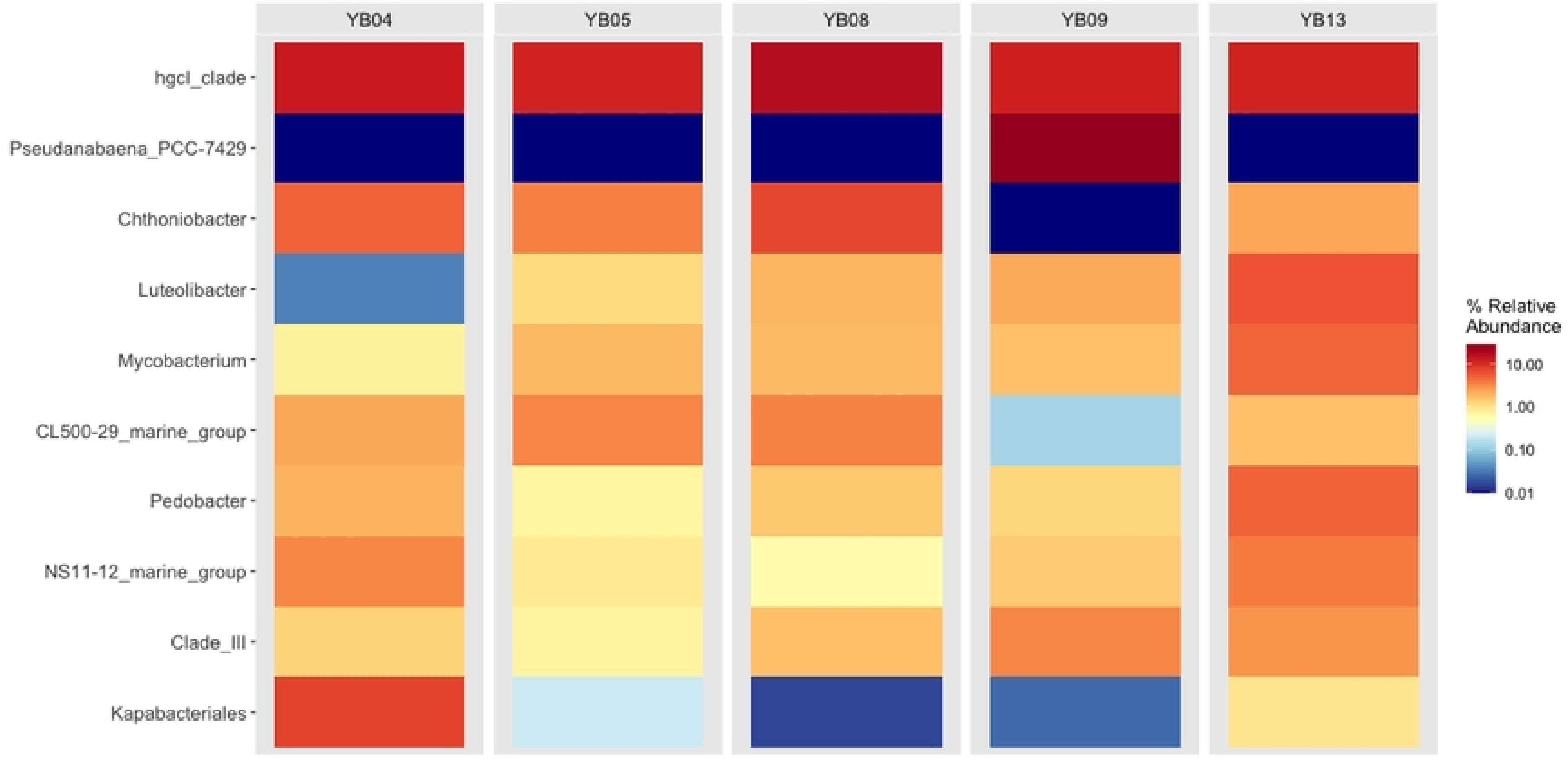
Heatmap showing the relative abundance (%) of the dominant bacterial genera in water samples collected from the northeast aquifer in Quintana Roo.

## 4. Discussion

The results of this study extend knowledge of the groundwater microbiome-bacterial diversity in the northeastern aquifer of Quintana Roo. Here, the Proteobacteria and Actinobacteriota were identified as the two dominant phyla across the wetland and sinkhole sites examined, and Cyanobacteria as predominant in the doline lake. The physicochemical variables measured in this study from different aquatic ecosystems (wetland, sinkholes, and doline lake) (Table 1) were very similar to those previously reported for this karst aquifer [16, 36], with slight variations among lakes and sinkholes [37]. Although the physicochemical conditions were not heterogeneous, high microbial richness was observed, with more than 1 600 ASVs recovered (Table 2). That diversity likely reflects microhabitat heterogeneity (e.g., gradients in light, oxygen, organic matter, and redox conditions), particulate versus planktonic niches, and the structural complexity of karst conduit and fracture networks that produce diverse ecological microenvironments [16], which is likely to be enough to provide the appropriate environment for microbial diversity as observed previously [37]. Moreover, the wetland site exhibited a rich oxygen environment >9-10 mg L^-1^, which might be consistent with heavy rainfall or episodic mixing events as described previously in the karst aquifer of the YP [38].

The most abundant phyla identified in this study have been frequently reported as dominant in this and other karst regions [23, 27, 37, 39, 40]. Moreover, bacterial lineages characterized from the different study sites in the YP (Fig. 3) are consistent with broader patterns of microbial ubiquity previously reported across terrestrial and subsurface habitats, including soils, geothermal systems, subsoils, and other karst environments, reinforcing the connectivity or the overlap of phyla observed in microbial pools of different environments [41, 42, 43]. Overall, studies in the Yucatan Peninsula have traditionally focused on using groundwater columns, sediment samples [26,39], aquatic microbial mats and microbialites from nearby systems (Bacalar Lagoon and Sian Ka’an), which have alluded to the diversity of bacterial assemblages and microbial richness in the region [27, 44, 45], albeit indirectly potentially representing the aquatic microbiota of the entire karst aquifer system.

In coastal karst aquifers, phylum-level relative abundances often differ between coastal and inland sinkholes because community composition reflects distinct roles in local biogeochemical cycles [26]. In this study, the relative abundance observed in the wetland sample and inland sinkholes was dominated by Actinobacteriota, Bacteroidota and Proteobacteria, which together accounted for 53-70% of bacterial diversity (Fig 3). The latter reveals a similar microbiome community composition in these inland water bodies, with the predominant phyla playing active roles in organic matter degradation, carbon cycling, chemoheterotrophy, and nutrient cycling within the aquifer [46, 47].

Moreover, the phylum-level profiles can mask important differences at lower taxonomic ranks, where relative abundance and potential functions can diverge [48]. However, in this study, the hgcl clade (Actinobacteriota) was the most abundant group shared across the wetland and all sinkholes (Fig 4), mirroring its commonness in other freshwater systems and suggesting a persistent role in oligotrophic carbon cycling [49].

This study also identified *Mycobacterium* as one of the dominant genera across all sites explored, with a particularly high relative abundance at site YB08 (sinkhole) (Fig 4). Given that most species in the *Mycobacterium* genus are opportunistic pathogens of humans and animals [50], their local enrichment warrants further investigation to assess potential public or animal health risks in these environments, especially under warm, eutrophic conditions [51].

Interestingly, the unusually high relative abundance of Cyanobacteria (29%) detected in the doline lake (Fig 3), dominated by the filamentous genus *Pseudanabaena* (Fig 4), differs from that reported for other karst sinkhole microbiomes in the region [26]. This result is consistent with the tendency of illuminated, shallow doline lakes and sinkholes to support bacterial proliferation and episodic blooms with the presence of Pseudanabaenales [52] and with the fact of observed fluctuations in cyanobacterial presence or abundance between bloom and non-bloom periods [53, 54]. Factors such as connectivity and recharge events can likely explain the presence and dominance of phototrophic taxa at this site and highlight how local hydrogeology and light availability drive spatial heterogeneity in karst microbiomes. Therefore, year-round sampling across a larger area of this aquifer would clarify whether the microbial community is temporally stable or primarily shaped by episodic events.

Although this and other studies are beginning to provide information on the dynamics of microbial communities associated with sinkholes in the YP karst aquifer, most efforts have focused on coastal areas in the aquifer’s northern and eastern regions. The YP karst aquifer harbors a still unknown number of sinkholes with distinct biogeochemical characteristics [16]. Therefore, an in-depth exploration of the YP karst ecosystem microbiome, including archaea, bacteria, and virome constituents, is needed to fully understand the spatial and temporal distribution of the diverse microbiome inhabiting this extensive karst aquifer.

One limitation of this study was the small sample size, necessarily imposed by limited resources. Even so, different community structures were evident in the three environments. As such, these baseline data should be useful for comparisons in future studies. Also, the episodic occurrence of cyanobacterial blooms merits targeted, higher-resolution sampling, given that the blooms highlight the vulnerability of karst groundwater to recharge-driven perturbations, land use, and other anthropogenic activities. The benefits of an expanded, year-round sampling effort across a larger area of the YP aquifer are apparent in securing a meaningful understanding of microbiome dynamics. Currently, there is little clarity on specific baseline microbial signatures indicative of undisturbed or disturbed (by local human activities) conditions. Similarly, it is unclear whether karst aquifer microbiomes exhibit natural spatial and/or temporal stability and fluxes, or are continuously shaped by episodic events, including anthropogenic ones. Finally, to prevent irreparable damage and establish conservation measures, it is essential to determine the extent to which anthropogenic activities influence the composition of both core and rare microbial communities and, in turn, affect water quality throughout the aquifer, on which many rely for fresh drinking water.

## Acknowledgements

The authors wish to express their gratitude to Dr. D. Laubitz, Director, PANDA Core for Genomics and Microbiome Research at the Steele Children’s Research Center, University of Arizona, Tucson, Arizona, for mentoring, advice, and helpful assistance with data analysis and interpretation.

## Data availability statement

The datasets generated during and/or analyzed during the current study are available from the corresponding author on reasonable request.

## Autor contributions

**C.H.Z**. Conceptualization, Data curation, Formal analysis, Funding acquisition, Resources, Supervision, Writing – original draft.

**V.H.C.J**. Investigation, Methodology

**G.R.G**. Formal analysis, Data curation, Investigation, Methodology, Validation

**M.C.D.L**. Formal analysis, Methodology, Writing – review & editing

**S.A.S**. Investigation, Methodology, Writing – review & editing

**O.A.M.V**. Investigation, Resources, Supervision

**J.K.B**. Resources, Investigation, Supervision, Writing – review & editing

**J.Q.G.M**. Validation, Resources, Writing – review & editing

